# Proteome-wide profiling of selective ER translocation inhibition in wild-type and Flavitransin-resistant cells

**DOI:** 10.64898/2026.12.17.774776

**Authors:** Marianne Croonenborghs, Becky Provinciael, Joren Stroobants, Annelies Stevaert, Kurt Vermeire

## Abstract

Flavitransin (FT) is a cyclotriazadisulfonamide (CADA) derivative with potent antiviral activity against dengue virus and related orthoflaviviruses through selective inhibition of viral polyprotein translocation into the endoplasmic reticulum (ER). Here, we investigated the cellular substrate profile of FT and the contribution of the Sec61 translocon to its activity. Quantitative whole-cell proteomics of wild-type HEK293T cells treated with FT identified 54 significantly downregulated proteins, accounting for less than 1% of the quantified proteome. The downregulated set consisted predominantly of secretory and membrane proteins associated with ER targeting or membrane insertion. Additional reporter-based flow cytometric analysis confirmed FT susceptibility of 21 selected proteomic hits, with IGF-1R and TMTC3 showing only weak inhibition under the tested conditions. The six previously established CADA substrates, including four identified in the proteomic dataset, showed differential sensitivity to FT, with EC_50_ values between 0.1 and 0.9 µM, with human CD4 showing the highest sensitivity. Cell-free translation/translocation assays further demonstrated concentration-dependent inhibition of ER translocation for selected substrates. In contrast, no proteins met the predefined criteria for differential protein abundance in FT-treated HEK293T cells carrying the FT resistance-conferring Sec61α A70V substitution, and reporter assays showed resistance across all 23 tested substrates. Together, these data demonstrate that FT has a highly selective multi-client profile and provide strong functional evidence that Sec61α is its cellular target.

## Introduction

Secretory and membrane proteins depend on the endoplasmic reticulum (ER) translocation machinery for their biogenesis, folding and correct localization (1, 2). Most of these proteins are translocated into the ER lumen or inserted into the ER membrane co-translationally through the Sec61 translocon (3, 4). The mammalian Sec61 complex consists of α, β and γ subunits, with Sec61α forming the protein-conducting channel through ten transmembrane helices (TMHs). In the closed state, the central pore is sealed by a movable plug helix (TMH2a), which is displaced upon channel opening to allow passage of nascent polypeptides into the ER lumen. The lateral gate, formed primarily by TMHs 2 and 7, enables hydrophobic segments to partition laterally into the ER membrane (4).

Co-translational ER targeting is initiated by hydrophobic targeting signals, including N-terminal signal peptides (SPs) and transmembrane domains (TMDs) of integral membrane proteins (1, 5). As these signals emerge from the ribosomal exit tunnel, they are typically recognized by the signal recognition particle (SRP), which directs the ribosome-nascent chain complex (RNC) to the ER membrane (6). Following engagement with Sec61, translation proceeds while the nascent polypeptide chain is translocated into the ER lumen or integrated into the ER membrane. During this process, lumenal maturation can include SP cleavage by the signal peptidase complex (SPC) and co-translational N-glycosylation by the oligosaccharyl transferase (OST) complex (7, 8).

Given its essential role in Sec61-dependent ER translocation of numerous secretory and membrane proteins, Sec61 has emerged as a pharmacological target. Several structurally diverse inhibitors have been identified, including mycolactone (9–12), cotransins (13, 14), decatransin (15), apratoxin A (16, 17), eeyarestatin I (18), ipomoeassin F (19), coibamide A (20), HUN-7293 (21), CAM741 (22, 23) and cyclotriazadisulfonamide (CADA) derivatives (24). Broad inhibition of Sec61-dependent protein translocation can be cytotoxic, and recent structure-guided work with coibamide A further underscores the need for strategies that improve target selectivity while minimizing systemic Sec61 engagement (25). By contrast, client-selective inhibitors offer the possibility of modulating restricted subsets of Sec61 substrates while limiting broader effects on secretory-pathway function (26–28).

A well-characterized example of a client-selective Sec61 inhibitor is CADA, a synthetic compound originally identified in an antiviral screening as a compound with anti-HIV activity, which was subsequently linked to downmodulation of human CD4 (huCD4), the primary receptor for HIV (29). Subsequent work established that CADA inhibits co-translational ER translocation of huCD4 in a targeting-sequence-dependent manner (24, 30, 31). Proteomic analysis of CADA-treated SUP-T1 cells further confirmed its pronounced client selectivity in T cells, identifying only a small subset of affected proteins (huCD4, SORT1, DNAJC3, ERLEC1 and PTK7), with huCD4 remaining the most sensitive substrate (31). In addition, the inducible T-cell co-stimulator 4-1BB was identified as a CADA substrate, providing a mechanistic basis for its CD8⁺ T-cell-dependent immunosuppressive effects (32).

The CADA analog Flavitransin (FT) (**Figure 1A**) was recently shown by our research group to potently inhibit all four dengue virus (DENV) serotypes, as well as Zika and yellow fever viruses (33). FT selectively targets the C-terminal TMD of the DENV capsid (C) protein (33), which is the first TMD encountered during DENV polyprotein synthesis and functions as a major Sec61-targeting sequence for initiation of co-translational translocation into the ER (33, 34). Because correct insertion and processing of the flavivirus polyprotein depend on its topology within the ER membrane (34), inhibition of this initial translocation step provides a mechanistic basis for the antiviral activity of FT (33).

**Figure 1.**
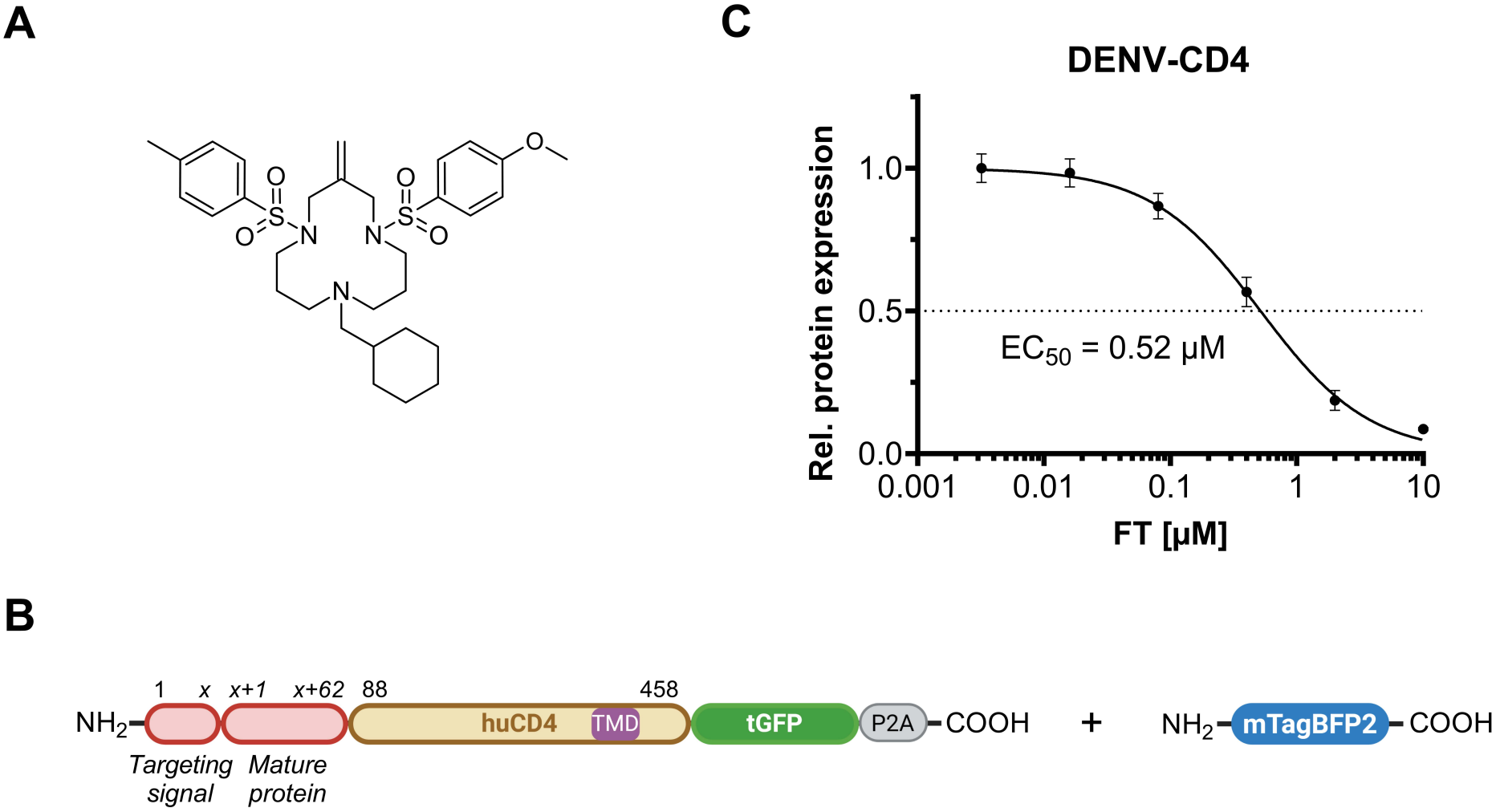
Flavitransin concentration-dependently inhibits DENV-CD4 expression in transfected HEK293T cells. ***(A)*** Chemical structure of Flavitransin (FT). ***(B)*** Schematic overview of the reporter construct comprising the substrate-derived N-terminal targeting region, including the targeting sequence and adjacent downstream sequence, fused to truncated human CD4 (huCD4; AA 88-458), followed by a tGFP-P2A-BFP cassette. tGFP is expressed as part of the substrate-huCD4 fusion and provides a readout of reporter protein expression, while BFP is expressed separately following P2A-mediated ribosomal skipping and serves as an internal construct-expression control. ***(C)*** Four-parameter concentration-response curve of FT in HEK293T cells transfected with DENV2 C_1-114_-prM_1-62_-huCD4_88-458_-tGFP-P2A-BFP construct as represented in (B). Transfected HEK293T cells were treated with the indicated concentrations of FT for 18 hours before harvesting and analysis of tGFP expression by flow cytometry. Values are mean ± SD (n=3).

Consistent with this mechanism, multiple lines of evidence implicate Sec61α as the functional target of CADA derivatives. Resistance selection by prolonged culture of human colorectal carcinoma (HCT)116 cells under FT pressure yielded FT-resistant variants carrying Sec61α substitutions in or near the plug and lateral gate regions, with A70V conferring a particularly strong resistance phenotype (33). Cryo-EM analysis of the related CADA derivative CK147 localized the compound adjacent to the plug helix on the lumenal side of Sec61, with resistance-conferring substitutions surrounding the proposed inhibitor-binding site (35). Complementary high-resolution structures of Sec61 bound to diverse inhibitors, including CADA, identified a common lipid-exposed inhibitor-binding pocket formed by the partially open lateral gate and plug domain (36). Nevertheless, the molecular basis underlying the pronounced client selectivity of CADA derivatives remains incompletely understood.

Our goal was to define the selectivity profile of FT and gain insight into why some Sec61 clients are susceptible to FT-mediated translocation inhibition, whereas others remain resistant. To this end, we performed quantitative whole-cell proteomics to identify FT-responsive cellular substrates in human embryonic kidney 293T (HEK293T) cells and cells carrying the FT-resistance-conferring Sec61α A70V substitution. Reporter-based assays were then used to validate selected proteomic hits and to compare their sensitivity, while cell-free translation/translocation assays directly assessed ER translocation for a subset of these substrates.

## Experimental procedures

### Compounds

Flavitransin (FT), formerly designated VGD020, was synthesized as previously reported (37) by TCG Lifesciences Pvt. Ltd. (Kolkata, India). A 10 mM stock solution was prepared in dimethyl sulfoxide (DMSO) and stored at room temperature.

### Cell culture

HEK293T cells (ATCC) and Sec61α A70V mutant HEK293T cells were cultured in Dulbecco’s Modified Eagle’s Medium (DMEM, Thermo Fisher Scientific) supplemented with 10% (v/v) fetal bovine serum (FBS, HyClone Cytiva).

### Sec61α A70V mutant HEK293T cells

The Sec61α A70V mutant HEK293T cell line used in this study was generated previously by CRISPR/Cas9-mediated homology-directed repair and sequence-validated at both the genomic and transcript levels, as described in detail elsewhere (33).

### Experimental Design and Statistical Rationale

#### Sample preparation for label-free mass spectrometry (MS)-based proteomic analysis

Wild-type (WT) and Sec61α A70V mutant HEK293T cells were treated for 18 hours with either 2 µM FT or 0.02% DMSO vehicle, with four independently treated and processed replicate wells per condition. Cells were harvested, washed with ice-cold DPBS and lysed in Pierce Radioimmunoprecipitation assay (RIPA) lysis and extraction buffer (Thermo Fisher Scientific), supplemented with cOmplete Protease Inhibitor Cocktail (Roche) and 400 µM phenylmethylsulfonyl fluoride (PMSF, Sigma). Protein concentrations were determined using the Pierce BCA Protein Assay Kit (Thermo Fisher Scientific). For each sample, 50 μg of protein was mixed with 10% SDS and 100 mM triethylammonium bicarbonate (TEAB) and processed using S-Trap microcolumns (ProtiFi) according to the manufacturer’s protocol. Briefly, proteins were reduced with 5 mM tris(2-carboxyethyl)phosphine, alkylated with 20 mM chloroacetamide, acidified with phosphoric acid, and digested on-column with sequencing-grade trypsin (1 μg per 50 μg protein) in 50 mM TEAB. Peptides were sequentially eluted with 50 mM TEAB, 0.2% formic acid (FA) in H₂O, and 0.2% FA in 50% acetonitrile (ACN). Eluted peptides were dried by vacuum centrifugation, desalted using C18 spin columns (Thermo Fisher Scientific) and dried again in a SpeedVac prior to liquid chromatography (LC)–MS analysis.

#### Nano liquid chromatography and mass spectrometry

Dried peptides were resuspended in 0.5% ACN and 0.1% FA, transferred to SureStart autosampler vials (Thermo Fisher Scientific), and 200 ng of peptide was injected onto a 50-cm µPAC analytical column (Thermo Fisher Scientific) maintained at 50 °C. Peptides were separated with a 68-minute method using solvent A (0.1% FA in water) and solvent B (0.1% FA in 80% ACN). The gradient consisted of 44 minutes increase of B from 1% to 22.5% and a final increase to 45% B up until 60 minutes. An additional 8 minutes of column wash at 99% B were added at the end of the gradient to ensure proper wash of the column. The flow rate was 0.250 µL/min by a Vanquish Neo nano-LC system (Thermo Fisher Scientific) in direct-injection configuration.

Peptides were analyzed on an Orbitrap Fusion Lumos (Thermo Fisher Scientific) mass spectrometer equipped with a nanoFlex ion source (Thermo Fisher Scientific) at a spray voltage of 2.1 kV operated in Data-Independent Acquisition (DIA) mode. Full scan MS spectra (390-910 m/z) were acquired with an Orbitrap detector at a resolution of 60000 at m/z 200, a maximum injection time of 50 ms and an AGC target value of 4E5. For data independent analysis, the isolation window was 10 Th and data were acquired in a 400-800 m/z range. Orbitrap detector resolution was set to 30,000. HCD fragmentation energy was 34%, maximum injection time 54 ms and an AGC of 4E5.

### Proteomics data processing and differential-expression analysis

Raw LC–MS/MS data were processed using Spectronaut 20.0 (Biognosys) in direct DIA mode, whereby a project-specific spectral library was generated directly from the DIA data. Spectra were searched against the UniProt human reference proteome (UP000005640) using default settings, with precursor and protein false discovery rates (FDRs) controlled at 1% (Q-value < 0.01). Protein quantification was performed using the default MS2 area-based quantification workflow with automatic cross-run normalization enabled. Oxidation of methionine and protein N-terminal acetylation were specified as variable modifications, whereas carbamidomethylation of cysteine was set as a fixed modification. Protein-level quantitative data were exported from the Protein Groups report, and the cross-run normalized PG. Quantity values were used for downstream statistical analyses and data visualization in R using in-house scripts.

The DIA abundance data were converted to log_2_ scale, samples were grouped by conditions and missing values were imputed using the Bayesian Principal Component Analysis (BPCA) approach. Protein-wise linear models combined with empirical Bayes statistics were used for differential expression analyses. The limma package from R Bioconductor was used to generate a list of differentially expressed proteins for each pair-wise comparison. Differentially expressed proteins in each pairwise comparison were determined by a cut-off of the adjusted *p*-value of 0.05 (Benjamini-Hochberg method) along with a log_2_ fold change (FC) ≤-1 or ≥1.

The mass spectrometry proteomics data have been deposited to the ProteomeXchange Consortium via the PRIDE (38) partner repository with the dataset identifier PXD088737.

Information on protein function, subcellular location and topology of membrane proteins was retrieved from the UniProt database. Sequences of signal peptides or transmembrane domains were retrieved from the UniProt database or predicted via the SignalP 6.0 server (39).

### Plasmids and molecular cloning

The dual-fluorescence reporter backbone was derived from the pEGFP-P2A-RFP expression vector originally provided by Prof. Ramanujan Hegde (MRC Laboratory of Molecular Biology, Cambridge, UK) (40). The sequence for enhanced green fluorescent protein (eGFP) was replaced by that of turbo GFP (tGFP) and the sequence for mCherry was replaced by that of mTagBFP2 (BFP). The resulting tGFP-P2A-BFP cassette was cloned into pcDNA3.1. A pcDNA3 expression vector encoding wild-type full-length huCD4 was kindly provided by Prof. Olivier Schwartz (Institut Pasteur, Paris, France). Full-length huCD4 was subsequently fused upstream of tGFP in the pcDNA3.1-tGFP-P2A-BFP backbone to generate the parental huCD4 reporter construct. The origin of the vectors expressing DNAJC3, ERLEC1 and PTK7 is described elsewhere (31). The source vectors used to generate the reporter constructs for validation, including plasmids obtained from Addgene (41–45), are listed in **Table S1**.

For substrate-specific reporter constructs, the native N-terminal targeting region of huCD4 was replaced by the corresponding N-terminal targeting region of each protein of interest. Unless stated otherwise, this region contained the targeting sequence together with 62 amino acids of the mature protein and was fused to truncated huCD4 lacking its native signal peptide and the first 62 amino acids, followed by tGFP-P2A-BFP. For secretory and type I membrane proteins, the inserted region contained the signal peptide and adjacent mature-protein sequence. For type II membrane proteins, the N-terminal cytosolic region together with the signal-anchor sequence was retained, whereas for multi-pass membrane proteins the appropriate N-terminal TMD-containing region was used. The DENV2 reporter was generated separately in the pCAGGS backbone as previously described (33). This construct comprised the full DENV2 capsid protein (C; amino acids 1-114) followed by the first 62 amino acids of prM, fused to truncated huCD4 (amino acids 88-458) and the tGFP-P2A-BFP reporter cassette.

### Cell-free translation and translocation

Truncated huCD4 comprising the extracellular D1 and D2 domains (huCD4 D1D2) and lacking N-glycosylation sites was generated by PCR as previously described (30). The Q5 Hot Start High-Fidelity 2X Master Mix (New England Biolabs) was used to amplify and linearize DNA of interest from the pcDNA3.1 plasmids by using custom primers containing adapter sequences. The HotStarTaq DNA Polymerase kit (Qiagen) and custom primers annealing to the adapter sequences were used to introduce the sequence elements required for subsequent *in vitro* transcription and translation. These PCR fragments were purified using the NucleoSpin Gel and PCR Clean-up kit (Macherey-Nagel) and transcribed *in vitro* using T7 RNA Polymerase RiboMAX system (Promega), followed by RNA purification using the NucleoSpin RNA clean-up kit (Macherey-Nagel).

Canine pancreatic rough microsomes (RM) were prepared as previously described (46). Purified mRNA was translated for 45 min at 30 °C in rabbit reticulocyte lysate (RRL, Promega) containing L-[^35^S]-methionine (Hartmann analytic GmbH) and RNase inhibitor RNasin (Promega). Translation reactions were performed in the presence or absence of RM and the indicated concentrations of FT; vehicle-control reactions contained 1% DMSO (46, 47). Where indicated, samples were treated with 253 ng/µL Proteinase K (PK, Roche) on ice for 30 minutes and proteolysis was quenched with 10 mM PMSF on ice. For inhibition of N-linked glycosylation, 100 µM NYT tripeptide (custom synthesized by IDT) was added to the translation reaction.

Samples were washed with buffer containing 80 mM KOAc, 2 mM Mg(OAc)_2_, 50 mM Hepes, pH 7.6, and membrane-associated radiolabeled proteins were isolated by centrifugation (10 min at 21,382 × g, 4 °C). To improve separation of translocated protein species from the full-length preprotein, samples were analyzed by sodium dodecyl sulfate (SDS)-polyacrylamide gel electrophoresis (PAGE) on hand-cast polyacrylamide gels consisting of a 4% (w/v) stacking and a 12.5% (w/v) separating gel. The polyacrylamide gels were dried using the Model 582 gel dryer (BioRad) and HydroTech Vacuum pump (BioRad) and exposed on a storage phosphor screen (PerkinElmer). Radiolabeled proteins were detected by phosphor imaging (Typhoon FLA 9500 imager, GE Healthcare Life Sciences) and quantified using the ImageQuant software (Cytiva).

### Transient transfection and flow cytometric analysis

Reporter analysis was performed using the previously established tGFP-P2A-BFP workflow (31). WT and Sec61α A70V mutant HEK293T cells were seeded at 8×10^5 cells/well in 6-well plates and incubated O/N. The following day, cells were transiently transfected with 2.5 µg plasmid DNA per well using lipofectamine LTX and PLUS Reagent, according to the manufacturer’s instructions. FT was added 6 hours after transfection as a fivefold serial concentration series and cells were incubated at 37 °C until the following day. The cells were collected, washed with ice-cold DPBS and fixed in DPBS containing 1% paraformaldehyde (PFA) before acquisition on a BD FACS Celesta flow cytometer (Becton Dickinson) using BD FACSDiva 8.0.1 (BD Biosciences). Data were analyzed in FlowJo X v10. tGFP-based reporter expression was normalized to the corresponding untreated control (set at 1.0).

### Statistical analysis and data presentation

Unless otherwise indicated, quantitative results are presented as mean ± standard deviation (SD) obtained from at least 3 independent experiments. The GraphPad Prism v11.0.1 software was used for statistical analysis and graphical presentation. EC_50_ values were estimated by four-parameter nonlinear regression. One-way ANOVA with Dunnett’s correction was used for the analysis of the *in vitro* translocation data. Statistical significance of huCD4 expression in Sec61α WT versus A70V mutant HEK293T cells was determined using two-way ANOVA with Bonferroni correction. Observed differences were considered statistically significant if *p*-values were \**p* < 0.05, \*\**p* < 0.01, \*\*\**p* < 0.001, \*\*\*\**p* < 0.0001.

## Results

### Flavitransin inhibits expression of a DENV-CD4 reporter

We previously showed that FT inhibits DENV and related orthoflaviviruses by targeting the first N-terminal SP-like TMD of the DENV2 viral polyprotein (33). To quantify the effect of FT on defined targeting sequences, we used a dual-fluorescence reporter system previously developed for CADA substrate analysis (31, 48). In this system, the N-terminal region of a substrate of interest, comprising the targeting sequence and the first 62 residues of the mature protein, is fused to truncated huCD4 lacking its native signal peptide and first 62 mature residues, followed by a tGFP-P2A-BFP cassette (**Figure 1B**). BFP is expressed as a separate cytosolic protein and serves as an internal construct-expression control. For the DENV reporter, this substrate-derived region comprised the full DENV2 capsid (C) protein (AA 1-114) and the first 62 amino acids of the pre-membrane (prM) protein.

Transfection of HEK293T cells with the DENV-CD4 construct resulted in approximately 80% transfection efficiency and robust tGFP expression. FT reduced DENV-CD4 expression in a concentration-dependent manner, with an EC_50_ of 0.52 µM (**Figure 1C**), consistent with the previously reported antiviral activity of FT against infectious DENV2 (EC_50_ = 0.21 µM) (33). These data confirm that the DENV-derived N-terminal targeting region is sufficient to confer FT sensitivity to the heterologous reporter.

### Flavitransin affects a small subset of the HEK233T proteome

To define the cellular substrate selectivity of FT, we performed whole-cell quantitative proteomics on wild-type HEK293T cells treated for 18 h with 2 µM FT (**Figure 2A**). This approach enabled simultaneous assessment of soluble secretory proteins and multiple classes of membrane proteins within the broader context of the cellular proteome. A total of 6,657 proteins were included in the quantitative dataset (**Table S2**), with differential expression defined using an adjusted *p*-value cut-off of 0.05 and a log2FC ≤-1 or ≥1. Using these criteria, 54 proteins (0.81% of the quantified proteome) were significantly downregulated and 5 proteins were significantly upregulated after FT treatment (**Figure 2B**). Importantly, at the 2 µM FT concentration used for proteomic profiling, no measurable reduction in metabolic activity of WT HEK293T cells was observed in a 96 h resazurin-based assay (**Figure S1**).

**Figure 2.**
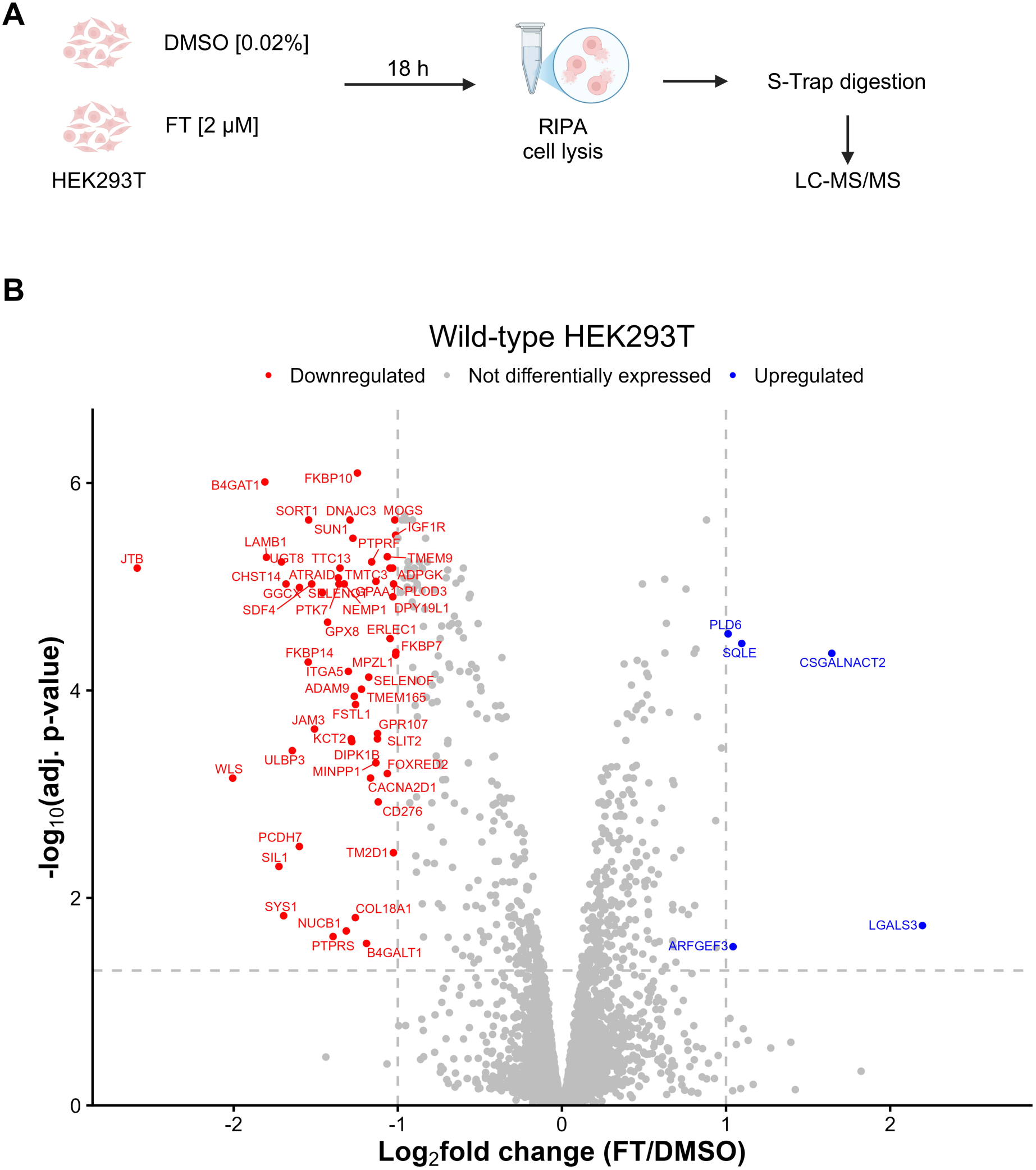
Proteomics workflow overview and volcano plot of differential expression between control and FT-treated wild-type HEK293T cells. *(A)* Schematic overview of the sample preparation and proteomics workflow. Wild-type HEK293T cells were treated with 2 µM Flavitransin (FT) or 0.02% DMSO for 18 hours, using four independently treated and processed replicate wells per condition. Cells were lysed in RIPA buffer and proteins were processed using S-Trap columns followed by overnight tryptic digestion. The resulting peptide samples were then subjected to quantitative LC-MS/MS analysis. *(B)* Volcano plot showing differential protein abundance in FT-treated versus DMSO-treated cells. Proteins with an adjusted *p* ≤ 0.05 and |log2FC| ≥1 were considered significantly differentially expressed. Of the 6,657 quantified proteins, 54 proteins were significantly downregulated (red) and 5 proteins were significantly upregulated (blue).

The 54 downregulated proteins comprised 40 proteins with cleavable signal peptides, including 5 secretory proteins, 12 soluble ER- or Golgi-resident proteins, 18 single-pass type I membrane proteins, 1 glycosylphosphatidylinositol (GPI)-anchored membrane protein and 4 SP-containing multi-pass membrane proteins. In addition, 7 hits were classified as type II proteins and 6 as multi-pass membrane proteins lacking a cleavable signal peptide (**Table S3**). Tetratricopeptide repeat protein 13 (TTC13) could not be confidently assigned to an established secretory or membrane-protein topology class. Although SignalP predicted an N-terminal signal peptide for TTC13 (**Figure S2**), experimental evidence for ER targeting and Sec61 dependence is currently lacking (39). All other downregulated proteins belonged to secretory or membrane-protein topology classes that typically engage the ER translocation or membrane-insertion machinery. Notably, the downregulated set also included previously characterized CADA substrates, namely DNAJC3, ERLEC1, PTK7 and SORT1 (31, 49).

### Reporter validation confirms differential sensitivity among FT substrates

Of the 54 downregulated proteins, 21 were selected for reporter-based validation. This set comprised the 4 previously established CADA substrates identified among the proteomic hits (DNAJC3, ERLEC1, PTK7 and SORT1) and 17 additional FT-responsive proteomic hits spanning different topology classes and a range of proteomic fold changes (**Table S3, highlighted in blue**). In addition, huCD4 and 4-1BB, which are not endogenously expressed in HEK293T cells and thus not quantified in the proteomics dataset, were included as established CADA reference substrates (29, 32). Using the reporter system described above (**Figure 1B**), FT-dependent changes in substrate expression were quantified by flow cytometry. A representative flow-cytometric profile of the huCD4 reporter is shown in **Figure S3**. The six established CADA substrates showed differential sensitivity to FT treatment, with EC_50_ values ranging from 0.1 µM to 0.9 µM and huCD4 remaining the most sensitive substrate (**Figure 3A**). Among the 17 additional proteomic hits, FT produced marked but variable reductions in reporter expression at 2 µM (**Figure 3B; Figure S4**). NEMP1 was among the most strongly affected substrates at this concentration, whereas insulin-like growth factor 1 receptor (IGF-1R) and TMTC3 showed only weak inhibition under the tested conditions.

**Figure 3.**
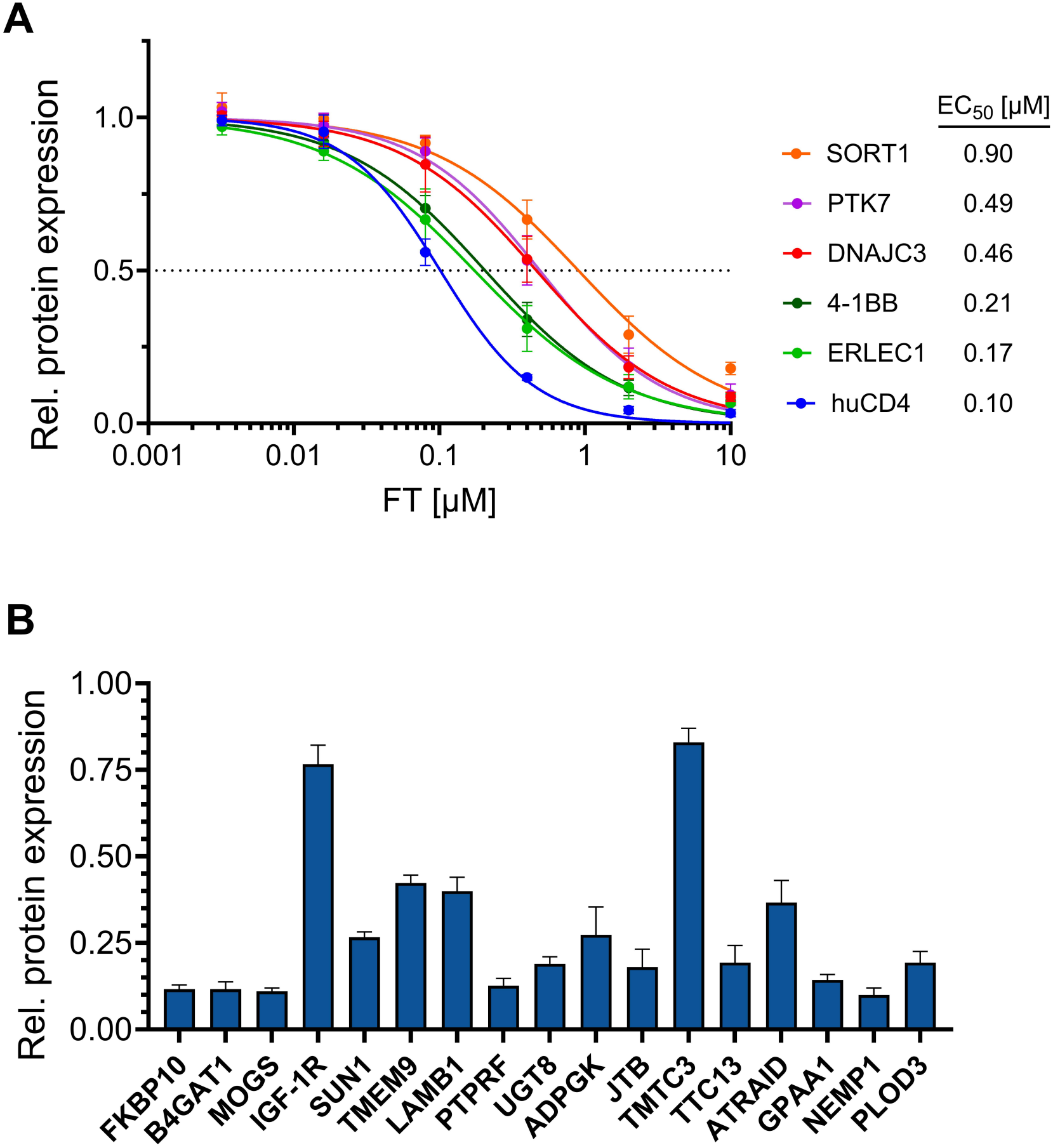
Reporter-based validation of differential substrate sensitivity to Flavitransin. HEK293T cells were transfected with reporter constructs containing the indicated substrate-derived targeting regions, as shown in Figure 1B, and treated with FT at the indicated concentrations for 18 hours. Reporter expression was quantified by flow cytometry and normalized to the untreated control. Values are mean ± SD (n = 3 independent experiments). ***(A)*** Four-parameter concentration-response curves for established CADA substrates and calculated EC_50_ values. ***(B)*** Reporter expression of the 17 additional proteomic hits after treatment with 2 µM FT for 18 hours.

### Cell-free assays confirm direct inhibition of ER translocation by FT

To determine whether reduced reporter expression reflected direct inhibition of ER translocation, we performed cell-free translation/translocation assays using rabbit reticulocyte lysate and canine pancreatic rough microsomes (**Figure 4**). Four SP-containing substrates with different FT sensitivities were selected: FKBP prolyl isomerase 10 (FKBP10; EC_50_ = 0.24 µM), receptor-type tyrosine-protein phosphatase F (PTPRF; EC_50_ = 0.24 µM), all-trans retinoic acid-induced differentiation factor (ATRAID; EC_50_ = 1.45 µM) and IGF-1R (EC_50_ = 8.10 µM) (**Figure S5**). Their N-terminal regions, each consisting of the SP and the first 62 residues of the mature protein, were fused to huCD4 D1D2 and the resulting constructs were translated in the presence of rough microsomes and increasing concentrations of FT. Translocation was assessed by SP cleavage or N-linked glycosylation, depending on the substrate, with proteinase K (PK) protection used as an additional readout.

**Figure 4.**
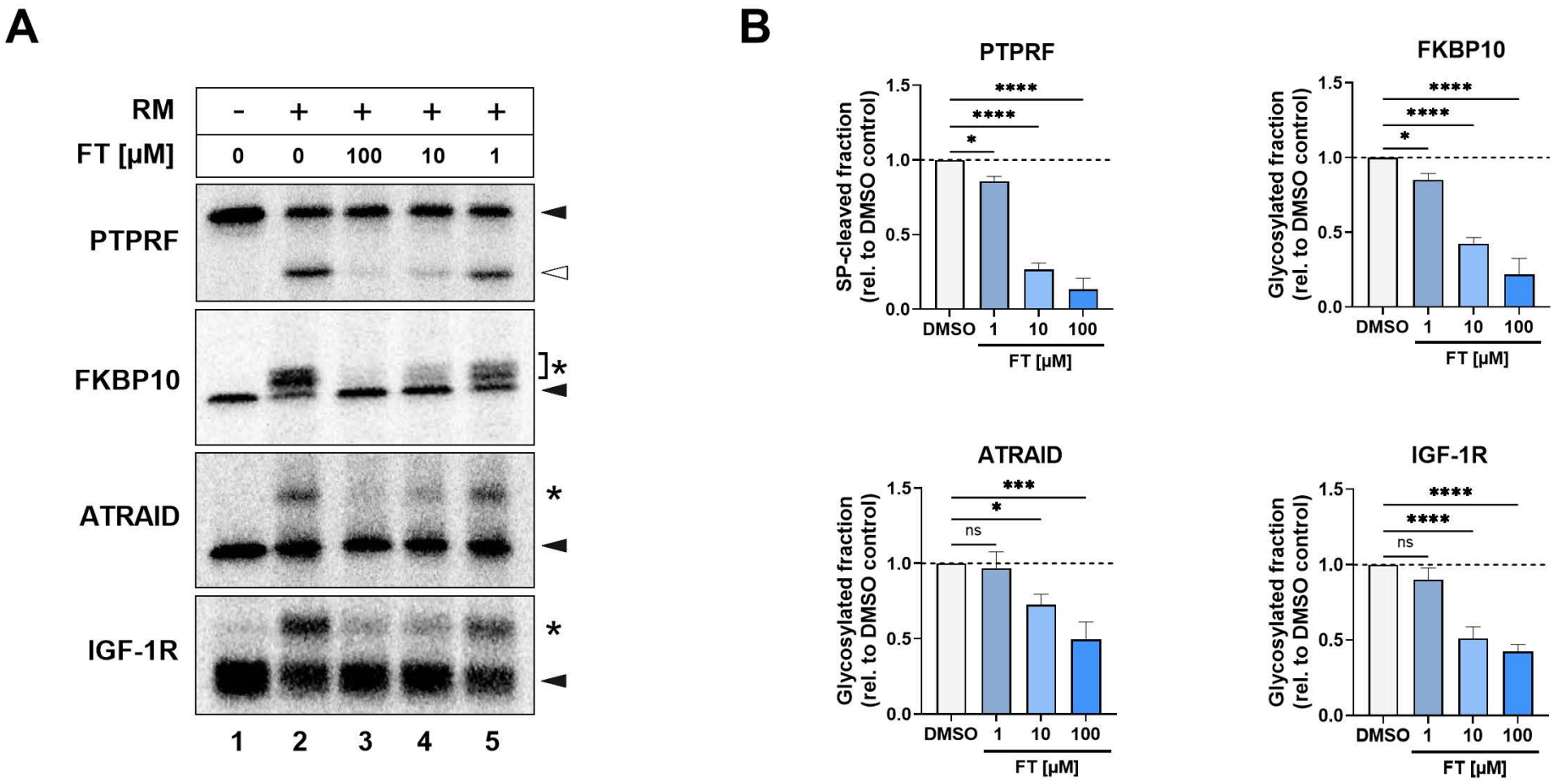
Flavitransin inhibits co-translational ER translocation of selected substrates in a substrate-dependent manner. Cell-free translation and translocation assays were performed using rabbit reticulocyte lysate supplemented with canine pancreatic rough microsomes (RM) and the indicated concentrations of FT. The N-terminal regions (consisting of the SP and the first 62 residues of the mature protein) of PTPRF, FKBP10, ATRAID and IGF-1R were fused to huCD4 D1D2 and used as substrates. Vehicle-control reactions contained DMSO. ***(A)*** Representative autoradiograms showing unprocessed preprotein (solid arrowhead), SP-cleaved mature protein (open arrowhead) and N-glycosylated translocated products (asterisk), as applicable to each substrate. ***(B)*** Quantification of the translocated fraction, based on the background-corrected signal intensity of the SP-cleaved product for PTPRF and glycosylated product(s) for FKBP10, ATRAID and IGF-1R. Translocation efficiency was calculated as the fraction of SP-cleaved/glycosylated protein relative to total protein signal. Relative translocation was determined by normalizing translocation efficiency in FT-treated samples to that of the corresponding DMSO control. Values are mean ± SD from 3 independent experiments. Statistical significance was determined by one-way ANOVA with Dunnett’s multiple-comparisons test versus the DMSO control; \**p* < 0.05, \*\**p* < 0.01, \*\*\**p* < 0.001, \*\*\*\**p* < 0.0001, ns = not significant.

During co-translational translocation of nascent polypeptide chains through the Sec61 translocon channel, the N-terminal SP is cleaved from the preprotein by a signal peptidase located in the lumen of the ER. This proteolytic cleavage gives rise to a mature protein with a slightly lower molecular weight (MW) that will appear as a faster-migrating band on the gel as compared to the preprotein (**Figure 4A**; top panel; open and solid arrowhead, respectively). For PTPRF, FT caused a clear concentration-dependent reduction in the SP-cleaved fraction, consistent with our flow cytometric data. Translocation of PTPRF was strongly inhibited at 10 and 100 µM FT, with inhibition reaching 73% and 87%, respectively (**Figure 4A-B**).

The other three substrates contain an N-glycosylation sequon in the N-terminal region of the mature protein. Translocation into the ER lumen of these polypeptide chains will produce N-glycosylated species of which the SP is removed, resulting in a mature protein with a net MW that is slightly higher than its preprotein (hence, a slower migrating band on the gel). As shown in Figure 4A, FT inhibited FKBP10 translocation in a concentration-dependent manner as determined by the glycosylated fraction, with inhibition reaching 58% and 78% at 10 and 100 µM, respectively (**Figure 4A-B**; asterisk). FKBP10 protein import into the ER lumen was subsequently verified by additional PK protection experiments in the absence or presence of a glycosylation competitor, allowing the identification of non-glycosylated, SP-cleaved species (**Figure S6**). FT also affected the co-translational translocation of ATRAID as evidenced by the reduction in the production of glycosylated ATRAID species (**Figure 4A**; asterisk), although the impact of FT on ATRAID protein translocation was less pronounced (51% inhibition at 100 µM), in line with its intermediate effect on cellular ATRAID expression in our reporter assay (**Figure 3B; Figure S5**). Finally, we examined IGF-1R, identified as a hit in the proteomics analysis but with rather limited FT-sensitivity in our reporter assay (**Figure S5**; EC_50_ 8.10 µM). The *in vitro* translocation assay revealed substantial inhibition of IGF-1R translocation by FT (determined by the glycosylated fraction), with 10 µM and 100 µM FT reducing translocation by 49% and 58%, respectively, indicating susceptibility of IGF-1R protein translocation to FT (**Figure 4A-B**).

Overall, these experiments support inhibition of ER translocation as the affected biogenesis step for selected proteomic hits.

### The Sec61α A70V substitution confers resistance to FT-mediated protein downregulation

Our previous cellular resistance studies identified several Sec61α substitutions associated with reduced FT sensitivity, including A70V, E78A, E232K and L449F (33). The A70V substitution, located in the lumenal loop at the edge of the Sec61α plug domain (**Figure 5A-B**), produced the strongest resistance phenotype. We therefore used the previously generated CRISPR-engineered Sec61α A70V HEK293T cell line to assess the dependence of the FT response on Sec61α. In these A70V mutant cells, transient huCD4 reporter expression was not inhibited over the tested FT concentration range in contrast to WT HEK293T cells (**Figure 5C**). A representative histogram of the huCD4 reporter expression in both WT and Sec61α A70V cell lines is presented in **Figure S3**. Furthermore, at 2 µM FT, reporter expression of the five other established CADA substrates (DNAJC3, ERLEC1, PTK7, SORT1 and 4-1BB) was strongly reduced in WT cells (**Figure 3A**), whereas it remained close to untreated-control levels in Sec61α A70V HEK293T cells (**Figure 5D**).

**Figure 5.**
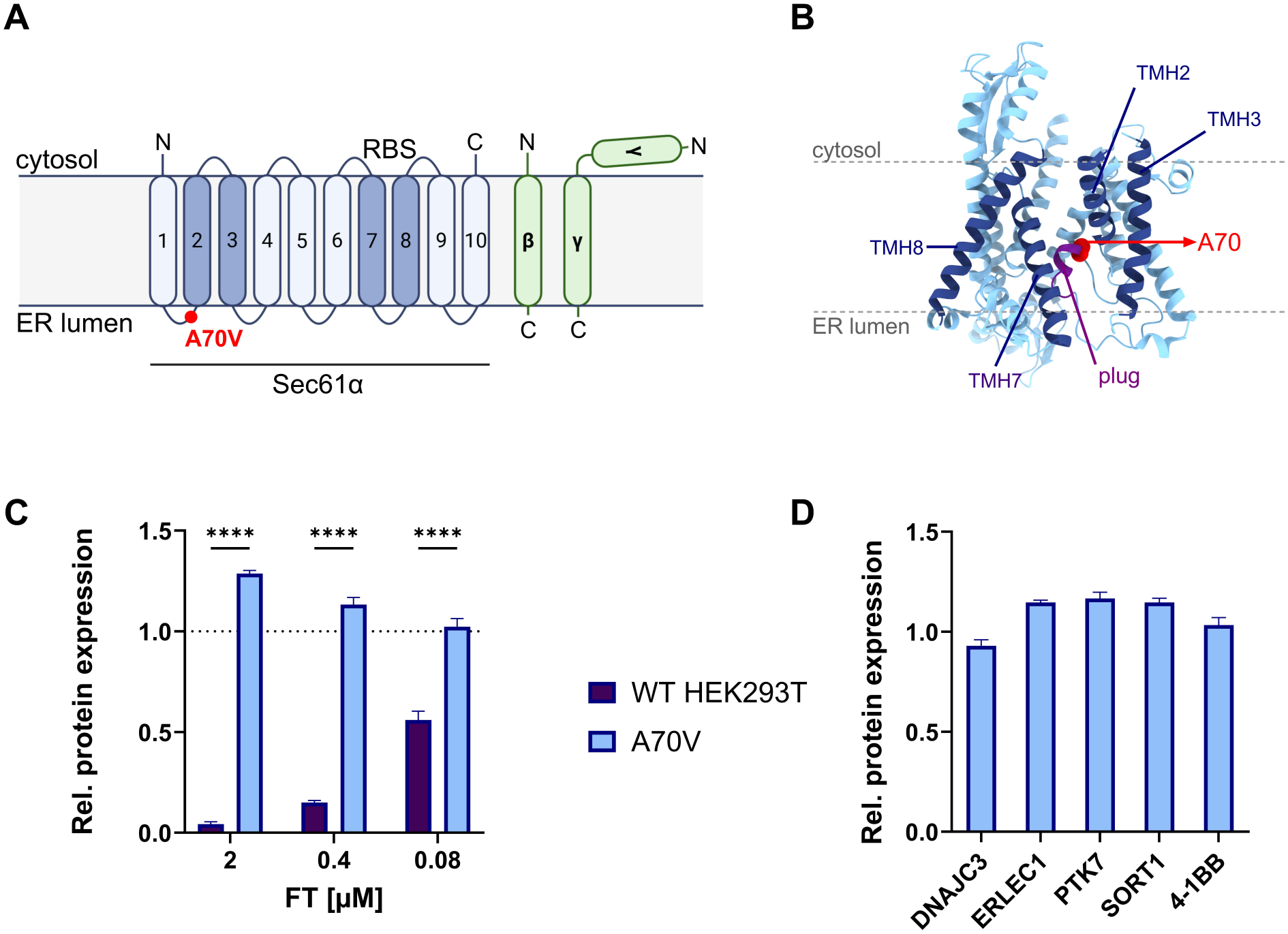
The Sec61α A70V substitution confers resistance to FT-mediated reporter inhibition. ***(A)*** Schematic representation of the Sec61 translocon. The Sec61α subunit (blue) consists of ten transmembrane helices (TMHs), of which TMHs 2, 3, 7 and 8 constitute the lateral gate region and are highlighted in darker blue. The Sec61β and Sec61γ subunits are depicted in green. The position of the A70V substitution is indicated in red. RBS = ribosome binding site. ***(B)*** Three-dimensional representation of Sec61α showing the A70 residue in red, the lateral gate region in dark blue and the plug domain in purple. The structure was visualized using UCSF ChimeraX 1.12 software based on PDB: 8DNV. ***(C-D)*** Wild-type and Sec61α A70V mutant HEK293T cells were transfected with the indicated reporter constructs and treated with FT for 18 h. Reporter expression was quantified by flow cytometry and normalized to the corresponding untreated control. Values are mean ± SD (n = 3 independent experiments). ***(C)*** Relative huCD4 reporter expression in wild-type and Sec61α A70V HEK293T cells treated with the indicated concentrations of FT. Statistical significance was determined by two-way ANOVA with Bonferroni correction, \*\*\*\**p* < 0.0001. ***(D)*** Reporter expression of the indicated established CADA substrates with 2 µM FT.

Whole-cell proteomics of Sec61α A70V HEK293T cells treated with 2 µM FT quantified 6,682 proteins across all samples, yet revealed no proteins meeting the predefined criteria for differential expression (**Figure 6A, Table S4**). Importantly, 52 of the 54 proteins that were downregulated in WT HEK293T cells were detectable in the proteome of Sec61α A70V HEK293T cells, with COL18A1 and FSTL1 as the only exceptions. This indicates that the resistance phenotype cannot be attributed to a general lack of expression or detection of these substrates in the mutant-cell background. Reporter analysis of the FT-sensitive hits (identified in WT HEK293T) likewise showed resistance to FT in Sec61α A70V cells (**Figure 6B**). Taken together, these results demonstrate that the A70V substitution confers FT resistance across the entire panel of FT-sensitive reporters tested and strongly support Sec61α as the functional cellular target of FT.

**Figure 6.**
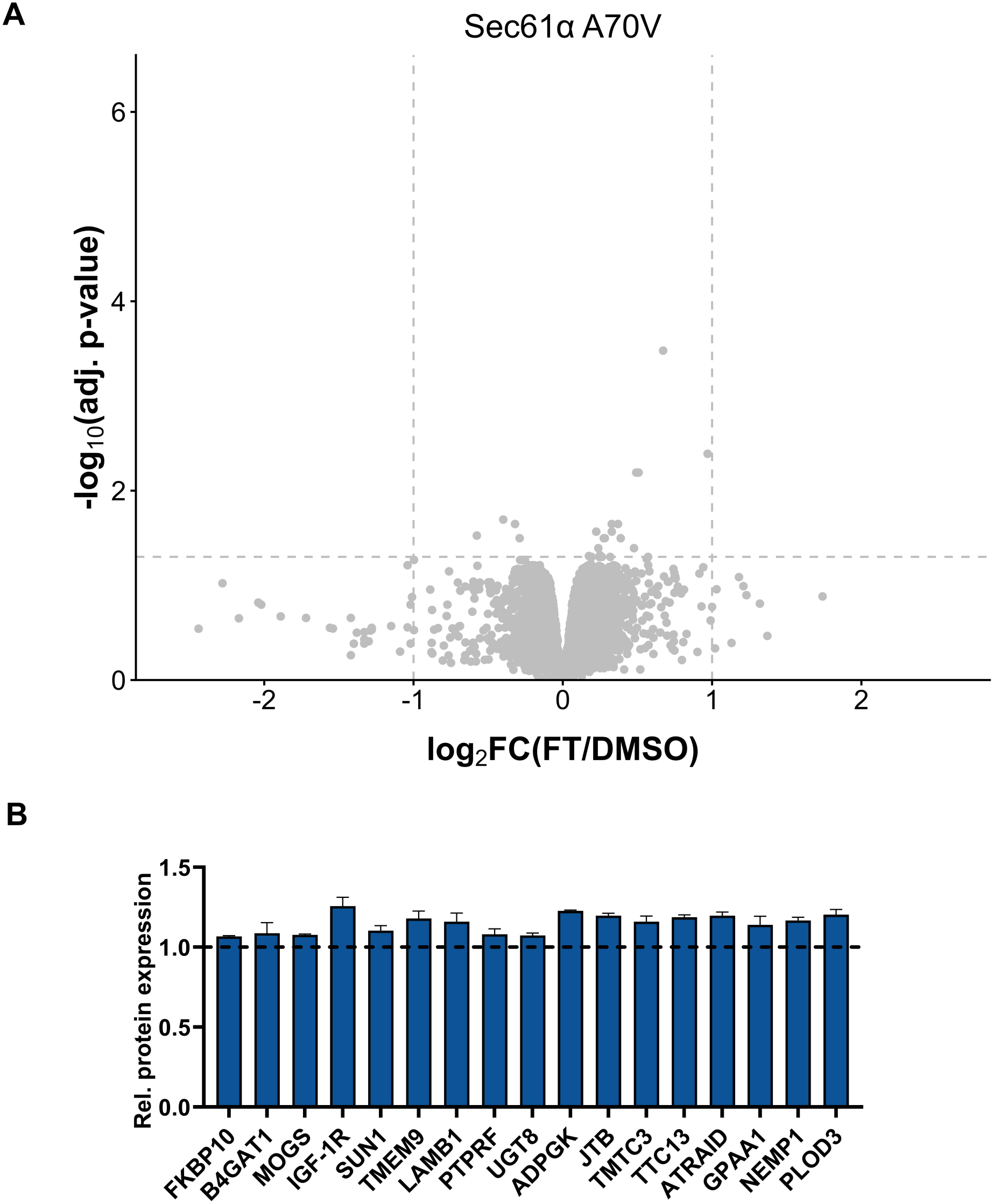
The Sec61α A70V substitution confers resistance to FT-mediated protein downregulation. ***(A)*** Volcano plot showing differential protein abundance in Sec61α A70V HEK293T cells treated with 2 µM FT or 0.02% DMSO for 18 h. Proteins with an adjusted *p* ≤ 0.05 and |log2FC| ≥ 1 were considered significantly differentially expressed. No proteins met these criteria. ***(B)*** Sec61α A70V mutant HEK293T cells were transfected with reporter constructs containing the indicated substrate-derived targeting regions and treated with 2 µM FT for 18 h. Reporter expression was quantified by flow cytometry and normalized to the untreated control. Values are mean ± SD (n = 3 independent experiments).

## Discussion

This study characterizes the cellular client profile of FT by combining whole-cell quantitative proteomics with reporter-based and cell-free translocation assays. Despite the central role of Sec61 in secretory and membrane protein biogenesis, only 54 of 6,657 quantified proteins were depleted by at least twofold after 18 h of FT exposure. This selective multi-client profile extends earlier work with the parent compound CADA, for which proteomic analysis of the SUP-T1 membranome identified only five sensitive proteins (31). Notably, the endogenous proteins identified as CADA substrates in that study were also detected as targets of the more potent analog FT in our current proteomics survey. However, FT also affected several membrane proteins that were not identified as CADA substrates in the previous proteomic study, and some of these were more strongly depleted than the established CADA substrates. Although the two studies cannot be compared directly because of differences in experimental design, this pattern suggests that the FT response may not simply reflect increased compound potency. Instead, it raises the possibility that structural modifications of the CADA scaffold can tune substrate selectivity towards distinct subsets of secretory and membrane proteins. This interpretation is consistent with other CADA-derived analogs, such as KZR-261, which displays increased potency and a broader, but still selective Sec61 client profile compared with CADA (50). Likewise, BL458 shows markedly increased potency against PD-L1 compared with CADA while retaining a restricted proteomic profile in GB138 cells (51). Interestingly, sixteen proteins significantly downregulated by BL458 were also identified in our FT-downregulated dataset, suggesting partial overlap in substrate selectivity between BL458 and FT.

Despite the identification of multiple FT-responsive clients, the overall proteomic response to FT remained limited. This is consistent with previous observations that FT did not induce a significant ER-stress response under the conditions tested (33) and with the absence of a measurable reduction in cellular metabolic activity at 2 µM FT in the present study (**Figure S1**). Although direct quantitative comparison across studies is limited, this restricted response contrasts with the broader proteome remodeling and proteostatic stress associated with less selective Sec61 inhibition (52–55). Importantly, FT combines this limited host-cell proteomic response with submicromolar inhibition of the DENV-derived reporter and potent antiviral activity against wild-type DENV and related orthoflaviviruses (33). Thus, efficient inhibition of a viral Sec61 client can occur under conditions that produce only limited detectable remodeling of the host-cell proteome, supporting further evaluation of FT as a potential antiviral candidate.

The composition of this restricted FT-responsive subset provides further insight into its client selectivity. Most affected proteins belonged to secretory or membrane protein classes dependent on ER targeting and Sec61-mediated biogenesis. Subcellular localization analysis of the downregulated proteins showed a predominance of proteins associated with the ER, plasma membrane, Golgi apparatus and extracellular compartment (**Figure S7**). Most affected proteins contained cleavable SPs, including secretory and type I integral membrane proteins, or belonged to type II or selected multi-pass membrane protein classes. Previous studies of CADA susceptibility have focused predominantly on substrates carrying cleavable signal peptides, whereas the potential sensitivity of proteins relying on non-cleavable signal-anchor sequences, including type II and multi-pass membrane proteins, has been much less explored. By contrast, no type III or tail-anchored (TA; type IV) membrane proteins were identified among the significantly downregulated proteins. Type III membrane proteins can access an alternative ER membrane complex (EMC)-mediated insertion pathway, thereby reducing their dependence on Sec61-mediated TMD insertion through the lateral gate (56). Tail-anchored proteins also use alternative post-translational insertion pathways, including the transmembrane recognition complex 40 (TRC40)-mediated pathway, which is the mammalian counterpart of the yeast Guided Entry of Tail-anchored proteins (GET) pathway (57). Similarly, quantitative proteomics of mycolactone-mediated Sec61 blockade showed preferential depletion of secretory, type I and type II membrane proteins, whereas no reduction in type III and TA membrane proteins was observed (52). The absence of type III and TA proteins from the FT-responsive set should nevertheless be interpreted as a proteomic observation rather than as evidence that all members of these topology classes are intrinsically resistant to FT.

The selective client profile identified by proteomics and the differential sensitivity of the targeting-region reporters jointly prompted us to examine whether susceptible proteins shared common targeting-sequence features. Comparison of the FT-sensitive signal peptide sequences revealed substantial sequence diversity and no obvious conserved linear motif (**Table S5**). The identified hits encompassed signal sequences with considerable variation in length, hydrophobicity and glycine/proline content. Our earlier CADA studies demonstrated that susceptibility depends on features of the targeting sequence and surrounding preprotein context rather than on a single short consensus motif (24, 30). Related work on cotransins showed that inhibitor susceptibility cannot be explained by a simple linear sequence motif or by signal-sequence hydrophobicity alone, whereas global profiling of human signal peptides demonstrated that subtle sequence differences and position-dependent physicochemical properties can markedly alter inhibitor sensitivity (26, 58). Overall, these observations indicate that targeting-sequence properties are important determinants of susceptibility but are unlikely to fully explain client selectivity.

Beyond targeting-sequence properties, the broader translocon context may also contribute to client selectivity. Recent studies in human cells have shown that translocon composition is dynamically remodeled according to the biogenesis requirements of the nascent substrate, including the recruitment of accessory factors involved in multi-pass membrane protein insertion and maturation (59, 60). These findings, together with the diverse set of FT-sensitive substrates identified in our proteomic analysis, support a model in which substrate susceptibility emerges from the interplay between targeting-sequence features, broader preprotein properties, and the dynamic Sec61 translocation machinery, rather than being dictated by a single sequence determinant (26–28, 35, 61).

Independent genetic and structural evidence further supports Sec61α as the functional target of FT. The loss of FT responsiveness in Sec61α A70V HEK293T cells implicates the Sec61 inhibitor-binding region in FT activity. Notably, the A70V substitution was originally identified through FT resistance selection in HCT116 cells (33). In line with this, our previous structural work with the related CADA derivative CK147 localized inhibitor binding adjacent to the Sec61 plug helix, with resistance-conferring substitutions clustering around this region (35). Recent high-resolution structures of Sec61 bound to diverse inhibitors, including CADA, revealed a common lipid-exposed inhibitor-binding pocket formed by the lateral gate and plug domain (36). Moreover, structural analysis of the client-selective cotransin variant KZR-8445 showed that inhibitor binding stabilizes the open lateral gate and traps selected signal peptides in a non-productive translocation state (27). Together, these studies converge on the lateral-gate/plug region as a central site of Sec61 inhibition and highlight inhibitor identity, targeting-sequence properties and translocon conformation as determinants of client susceptibility (24, 26, 27, 30, 35, 36).

Some limitations arise from the experimental design of this study. First, the identified substrate spectrum depends on the HEK293T proteome, as well as on protein abundance and turnover. As a result, low-abundance proteins and proteins with long half-lives may be missed. Likewise, proteins impaired in ER translocation may remain detectable if they are not efficiently degraded. Recent work showed that certain mislocalized proteins undergo N-terminal signal peptide trimming, which reduces their propensity to aggregate and allows them to persist in the cytosol without being degraded (62). Consequently, impaired ER translocation may not necessarily result in reduced steady-state protein abundance. Whole-cell proteomics also does not directly quantify the secretome, so effects on secreted proteins may be underestimated. Second, steady-state protein abundance can reflect both direct effects on protein biogenesis and secondary effects on protein stability or cellular homeostasis. In addition, depletion of proteins involved in ER proteostasis, including factors supporting nascent-chain folding and conformational maturation, could secondarily affect the biogenesis or stability of other Sec61-dependent client proteins. The 18 h exposure period was selected to limit such indirect effects while allowing changes in protein abundance to become detectable. Third, the reporter assays primarily assess the N-terminal targeting region in a heterologous construct and do not fully reproduce native protein biogenesis, particularly for multi-pass membrane proteins, for which downstream transmembrane domains and overall topology may influence Sec61 engagement (59, 60). Cell-free translocation assays provide more direct evidence of translocation inhibition, but only for the selected substrates tested. Therefore, the 54 downregulated proteins should be viewed as a high-confidence subset of FT-responsive cellular proteins rather than an exhaustive list of direct FT substrates.

Despite these limitations, the convergence of quantitative proteomics, targeting-sequence reporters, cell-free translocation assays and the Sec61α A70V resistance phenotype provides a coherent mechanistic picture of FT activity. Rather than acting as a broad inhibitor of secretory pathway function, FT affects a restricted set of Sec61 clients. Our data, together with previous mechanistic studies, support a model in which susceptibility is shaped by targeting-sequence and preprotein context as well as the state of the translocon. In combination with its potent inhibition of orthoflavivirus polyprotein translocation, this selectivity supports the broader concept that Sec61 can be pharmacologically modulated in a client-selective manner and provides a framework for defining the molecular features that could enable increasingly selective CADA-derived inhibitors.

## Acknowledgements

We thank the collaborators from Proteomics Leuven - Laboratory of Applied Mass Spectrometry (LAMaS) for their valuable contribution to the proteomic analysis. We thank Eef Meyen for excellent technical assistance and Dr. Haitham Mohamed Sedky Abdallah for assistance with bio-informatic analyses and R scripting.

## Data Availability

The mass spectrometry data produced in this work have been deposited to the ProteomeXchange Consortium via the PRIDE partner repository under identifier PXD088737.

## Supplemental data

This article contains supplemental data.

## Author contributions

K.V. and M.C. conceptualization; M.C. data curation; M.C. formal analysis; K.V. funding acquisition; M.C., B.P. and J.S. investigation; M.C. and K.V. methodology; K.V. project administration; K.V. resources; M.C. software; K.V. supervision; M.C., A.S. and K.V. validation; M.C. visualization; M.C., A.S. and K.V. writing - original draft; M.C., A.S. and K.V. writing - review and editing.

