## Supplement for "Proteome-wide profiling of selective ER translocation inhibition in wild-type and Flavitransin-resistant cells"

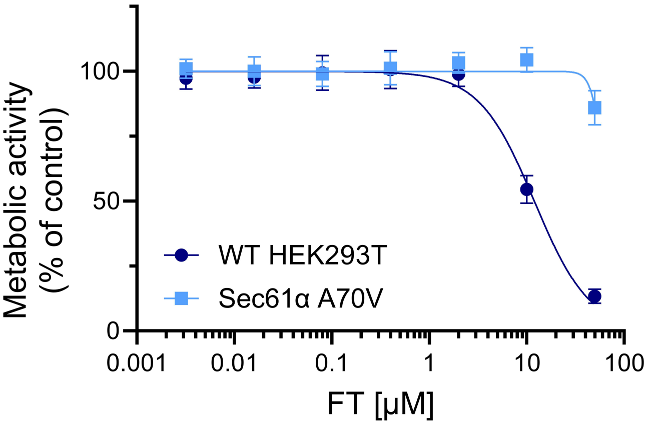


**Figure S1. The A70V substitution in Sec61α confers resistance to FT-induced cytostatic effects.** Four-parameter concentration-response curves of Sec61α wild-type (WT) or A70V mutant HEK293T cells treated with different concentrations of FT. Cells were seeded in a black-walled 96-well view plate at a density of 25,000 cells/mL in DMEM + 10% FCS medium. FT was added as a 5-fold serial dilution. The cells were incubated for 96 h at 37 °C in the presence of compound, after which the resazurin-based solution alamarBlue HS (Thermo Fisher Scientific) was added to the wells. After an incubation period of 3 h at 37 °C, fluorescence intensity was measured with the Tecan Spark microplate reader (Tecan, Männedorf, Switzerland) using an excitation wavelength of 520 nm and an emission wavelength of 590 nm. The data were normalized to the DMSO-treated plate average (set at 100%).

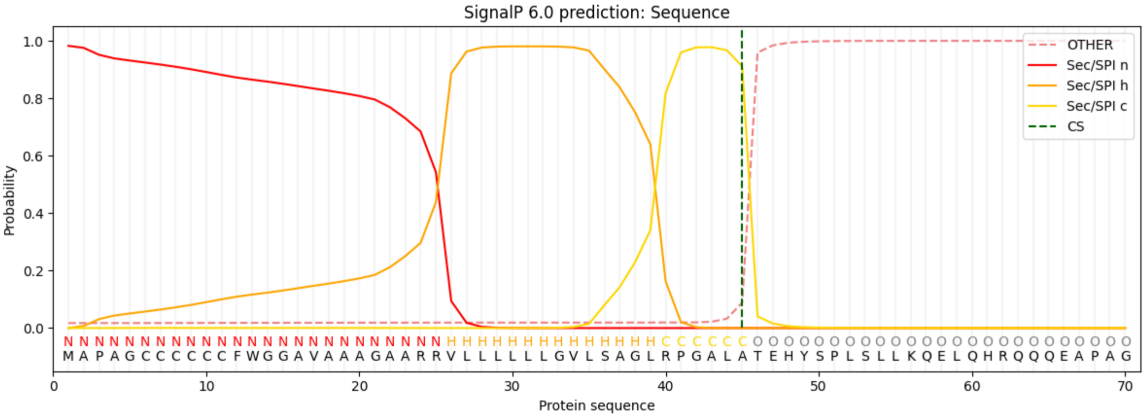


**Figure S2. SignalP prediction of the N-terminal signal peptide of tetratricopeptide repeat protein 13 (TTC13; UniProt ID: Q8NBP0).** Analysis using the SignalP 6.0 server predicted the presence of an N-terminal signal peptide with a probability score of 0.911. The predicted signal peptide, including the n-, h- and c-regions, and the predicted cleavage site are indicated.

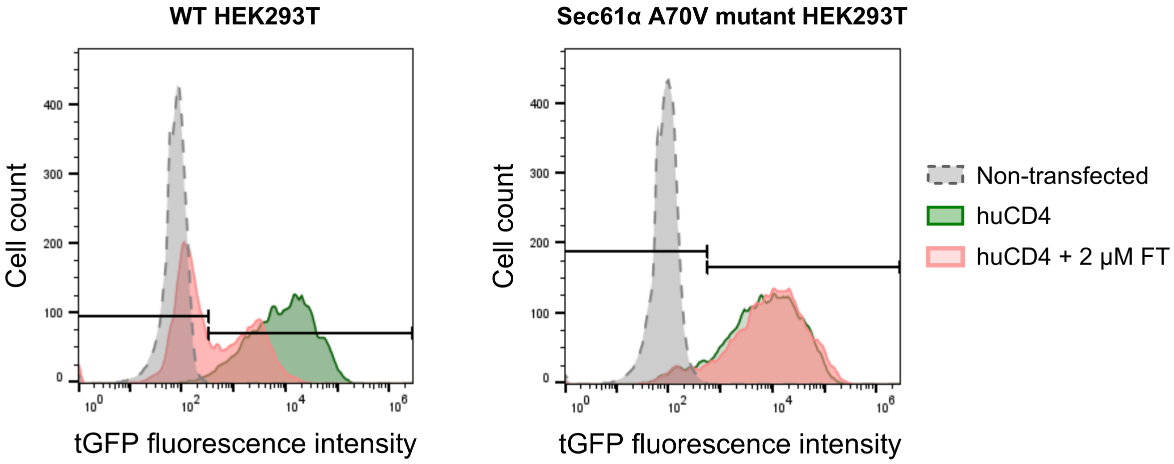



**Figure S3. Flow cytometric analysis of FT-mediated inhibition of huCD4 reporter expression in Sec61α wild-type (WT) and A70V mutant HEK293T cells.** Representative flow cytometric histograms showing the distribution of tGFP fluorescence intensity in cells transfected with the huCD4 reporter, as depicted in Figure 1B. At least 7,000 cells were analyzed per condition. Non-transfected cells are shown in grey (dotted line), untreated transfected cells in green and FT-treated (2 µM) transfected cells in pink. Histograms are representative of three independent experiments.

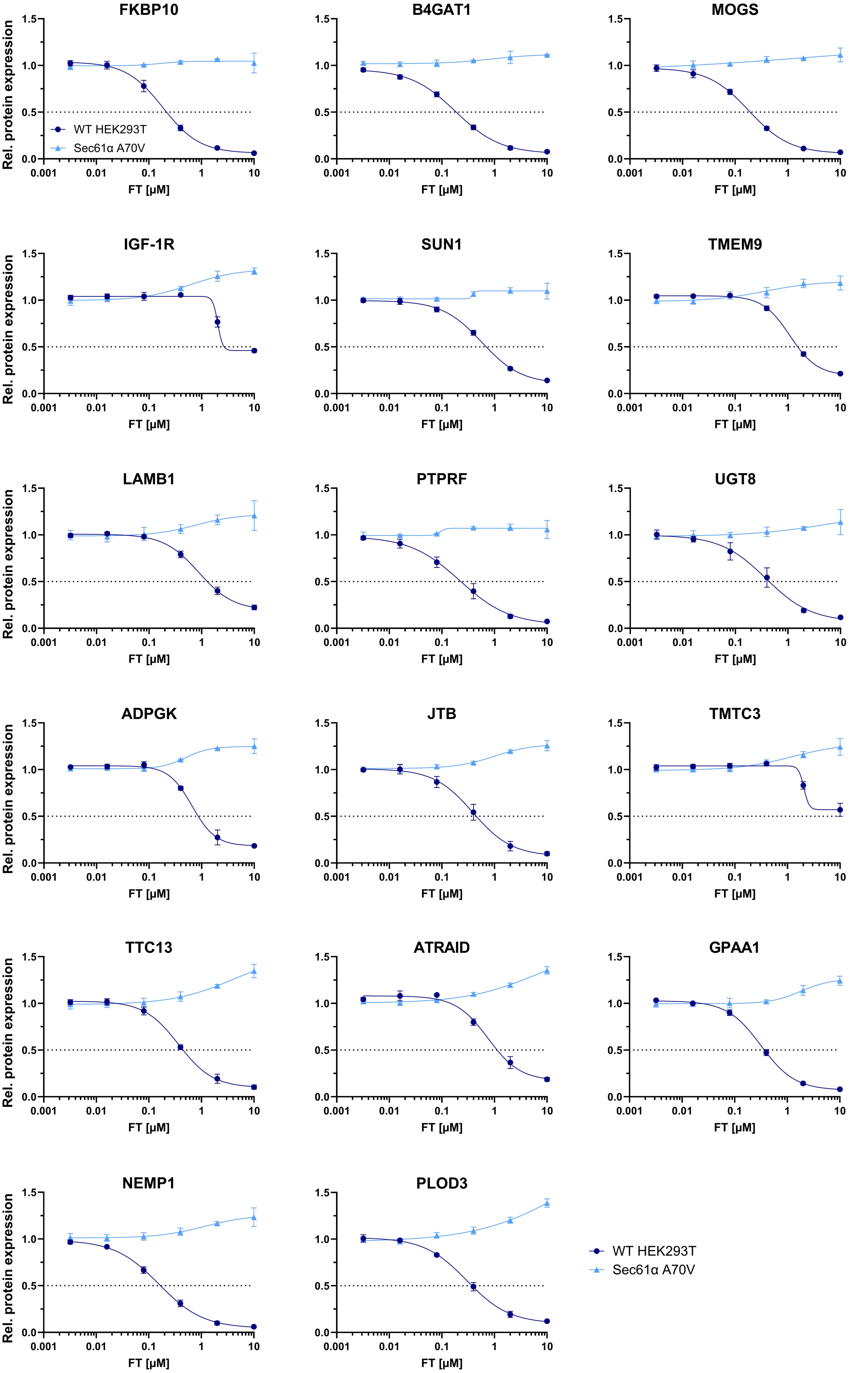


FKBP10
Rel. protein expression
1.5
1.0
0.5
0.0
0.001 0.01 0.1 1 10
FT [µM]
WT HEK293T
Sec61α A70V

B4GAT1
1.5
1.0
0.5
0.0
0.001 0.01 0.1 1 10
FT [µM]

MOGS
1.5
1.0
0.5
0.0
0.001 0.01 0.1 1 10
FT [µM]

IGF-1R
Rel. protein expression
1.5
1.0
0.5
0.0
0.001 0.01 0.1 1 10
FT [µM]

SUN1
1.5
1.0
0.5
0.0
0.001 0.01 0.1 1 10
FT [µM]

TMEM9
1.5
1.0
0.5
0.0
0.001 0.01 0.1 1 10
FT [µM]

LAMB1
Rel. protein expression
1.5
1.0
0.5
0.0
0.001 0.01 0.1 1 10
FT [µM]

PTPRF
1.5
1.0
0.5
0.0
0.001 0.01 0.1 1 10
FT [µM]

UGT8
1.5
1.0
0.5
0.0
0.001 0.01 0.1 1 10
FT [µM]

ADPGK
Rel. protein expression
1.5
1.0
0.5
0.0
0.001 0.01 0.1 1 10
FT [µM]

JTB
1.5
1.0
0.5
0.0
0.001 0.01 0.1 1 10
FT [µM]

TMTC3
1.5
1.0
0.5
0.0
0.001 0.01 0.1 1 10
FT [µM]

TTC13
Rel. protein expression
1.5
1.0
0.5
0.0
0.001 0.01 0.1 1 10
FT [µM]

ATRAID
1.5
1.0
0.5
0.0
0.001 0.01 0.1 1 10
FT [µM]

GPAA1
1.5
1.0
0.5
0.0
0.001 0.01 0.1 1 10
FT [µM]

NEMP1
Rel. protein expression
1.5
1.0
0.5
0.0
0.001 0.01 0.1 1 10
FT [µM]

PLOD3
1.5
1.0
0.5
0.0
0.001 0.01 0.1 1 10
FT [µM]

WT HEK293T
Sec61α A70V

**Figure S4. Concentration-response analysis of targeting-region reporter constructs in Sec61α WT and A70V HEK293T cells.** Sec61α WT or A70V mutant HEK293T cells were transfected with reporter constructs containing the indicated substrate-derived targeting regions, as shown in Figure 1B, and treated with increasing concentrations of FT for 18 hours. Reporter expression was quantified by flow cytometry and normalized to the untreated control. Values are mean ± SD (n = 3 independent experiments).

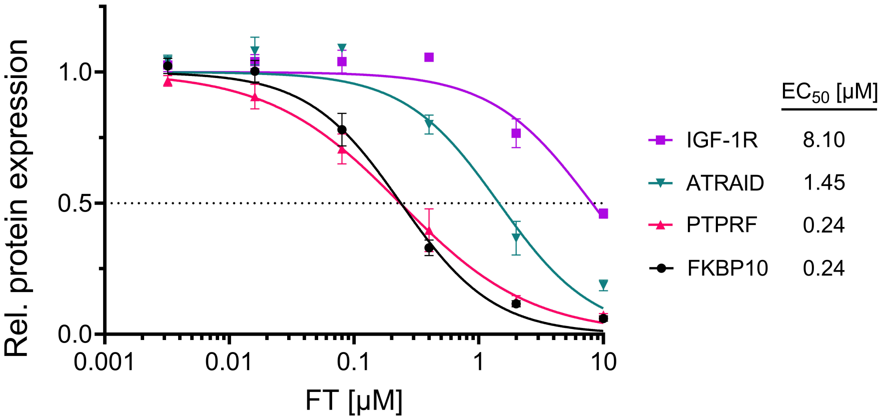


**Figure S5. Concentration-response analysis of targeting-region reporter constructs selected for cell-free translocation assays**. Four-parameter concentration-response curves of wild-type HEK293T cells transfected with reporter constructs containing the indicated substrate-derived targeting regions that were selected for subsequent cell-free translocation assays. The transfected cells were treated with increasing concentrations of FT for 18 h, and reporter expression was quantified by flow cytometry. Calculated $EC_{50}$ values are indicated.

| | | | | | | | | | | | | | | | | | | |
|---|---|---|---|---|---|---|---|---|---|---|---|---|---|---|---|---|---|---|
| **PK** | - | - | - | - | - | - | - | - | - | + | + | + | + | + | + | + | + | + |
| **NYT** | - | - | - | - | - | + | + | + | + | - | - | - | - | - | + | + | + | + |
| **RM** | - | + | + | + | + | + | + | + | + | - | + | + | + | + | + | + | + | + |
| **FT [µM]** | 0 | 0 | 100 | 10 | 1 | 0 | 100 | 10 | 1 | 0 | 0 | 100 | 10 | 1 | 0 | 100 | 10 | 1 |

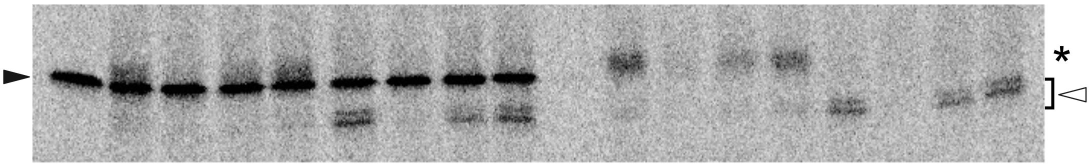


**Figure S6. Proteinase K protection supports FT-dependent inhibition of FKBP10 ER translocation *in vitro*.** Representative autoradiogram of radiolabeled FKBP10 comprising the FKBP10 SP and the first 62 amino acids of the mature protein fused to huCD4 D1D2. Cell-free translation and translocation were performed in rabbit reticulocyte lysate in the presence or absence of canine pancreatic rough microsomes (RM) and the indicated concentrations of FT. The NYT tripeptide was included to inhibit N-linked glycosylation, allowing translocation to be assessed independently of glycosylation-dependent mobility shifts. Where indicated, samples were treated with proteinase K (PK) to assess protection of translocated products within the microsomes. The unprocessed preprotein is indicated by a solid arrowhead, the SP-cleaved products by an open arrowhead, and the N-glycosylated mature products by an asterisk. The persistence of PK-protected products in the presence of RM supports microsomal translocation, whereas their concentration-dependent reduction by FT is consistent with inhibition of ER translocation. One representative experiment out of two is shown.

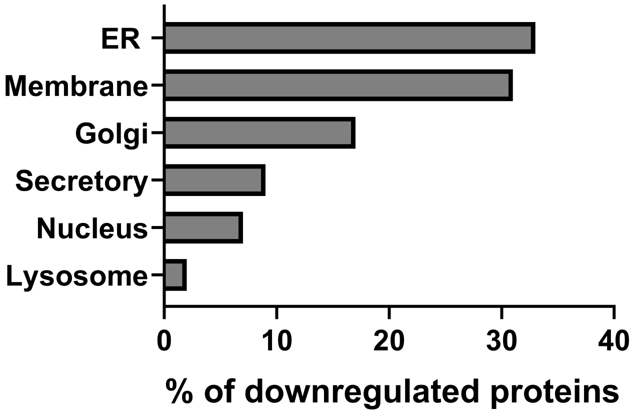


**Figure S7. Subcellular localization of significantly downregulated proteins identified in the WT proteomics analysis (log2FC $\leq -1$, adjusted $p \leq 0.05$).** Significantly downregulated proteins were categorized according to their annotated subcellular localization, as retrieved from UniProt. The proportion of proteins associated with each cellular compartment was determined. To avoid double counting, each protein was assigned to a single subcellular location.
